# Mast cells promote Malignant Peripheral Nerve Sheath Tumor progression and regulate dynamics of the immune microenvironment

**DOI:** 10.64898/2026.12.07.772028

**Authors:** Alexa P. Sheehan, Amanda Scherer, Wade R. Gutierrez, Jeffrey Rytlewski, Akshaya Warrier, Gavin R. McGivney, Nina Carnevale, Rebecca D. Dodd

## Abstract

Malignant peripheral nerve sheath tumors (MPNSTs) are aggressive sarcomas with poor clinical outcomes and limited therapeutic options. Similar to their benign precursor lesions, neurofibromas, MPNSTs are enriched in mast cells. However, the contributions of mast cells to MPNST development, progression, and immune regulation remain poorly understood. Here, we investigated the contribution of mast cells to MPNST development, tumor growth, and immune remodeling using somatic CRISPR/Cas9 tumorigenesis coupled with Cre/loxP-based genetic control of the tumor microenvironment. Using complementary genetic mast cell ablation models, we show that constitutive mast cell deletion delays MPNST onset in an autochthonous CRISPR/Cas9-driven mouse model. Furthermore, *in vivo* intervention studies demonstrate that depletion of mast cells in established MPNSTs significantly attenuates tumor growth. Immune profiling revealed that mast cell deletion remodels the MPNST microenvironment, reducing regulatory T cells (Tregs) while altering myeloid cell populations. Co-culture studies demonstrate that mast cells promote Treg enrichment and M2-like macrophage polarization, effects that were enhanced by the MPNST-derived ligand, stem cell factor (SCF). To assess therapeutic relevance, we evaluated imatinib, a multi-kinase inhibitor that targets mast cells, which suppressed tumor growth and induced immune alterations that partially overlap with genetic mast cell depletion. Together, these findings establish mast cells as important regulators of MPNST progression and immune polarization, identifying mast cell-associated pathways as potential therapeutic targets for remodeling the immunosuppressive tumor microenvironment.

## Introduction

Malignant peripheral nerve sheath tumors (MPNSTs) are aggressive sarcomas of Schwann cell lineage. The 5-year survival rate for MPNSTs is less than 50%, and new treatment options are urgently needed (1). Although the genetic alterations driving MPNST development have been extensively studied, the contribution of the immune microenvironment to tumor initiation and progression remains poorly understood. Many MPNSTs are characterized by an immunosuppressive microenvironment, which may contribute to poor therapeutic responses and limited efficacy of immune checkpoint blockade (2,3). Understanding how immune populations influence MPNST development and progression is therefore essential for identifying new therapeutic vulnerabilities.

Approximately half of MPNSTs arise in patients with Neurofibromatosis Type 1, a tumor predisposition syndrome caused by germline mutations in neurofibromin (*NF1*), which encodes a RAS GTPase-activating protein. These patients frequently develop plexiform neurofibromas (PNFs), benign tumors that grow along peripheral nerves and can progress to MPNSTs following additional genetic alterations. Neurofibromas contain a complex immune microenvironment, with abundant macrophages and mast cells. Mast cells are tissue-resident, c-KIT-expressing immune cells that play complex and context-dependent roles in cancer, exhibiting both pro- and anti-tumor functions (4–7). Through selective release of cytokines and other mediators, mast cells can modulate T cell function and coordinate broader immune responses within tissues (4,8–11). Importantly, mast cells are critical contributors to neurofibroma formation (12–14), but their role in MPNSTs is not well understood. Our previous studies demonstrated that mast cells are enriched in rapidly-growing MPNSTs arising in both *Nf1* ^+/-^ mice and patients with Neurofibromatosis (15), raising the possibility that mast cells actively contribute to MPNST progression and regulation of the immune microenvironment.

Due to their abundance in PNFs and MPNSTs, mast cells have been attractive target for therapeutic intervention. Multiple preclinical and clinical studies of neurofibromas and MPNSTs have evaluated imatinib, a receptor tyrosine kinase inhibitor that targets c-KIT and additional kinases (16)(17). However, these studies reported limited or variable therapeutic efficacy of imatinib monotherapy. Because imatinib inhibits multiple kinase pathways, these studies were unable to directly establish the contribution of mast cells to MPNST development and progression. Moreover, the extent to which mast cells regulate the immune microenvironment in MPNSTs, and whether pharmacologic intervention can alter these immune networks, remains unexplored. Addressing these questions could reveal opportunities for combination therapies designed to enhance anti-tumor immunity.

A major barrier to investigating mast cell function in MPNSTs has been the difficulty of independently manipulating tumor cells and the surrounding immune microenvironment *in vivo*. To overcome this limitation, we developed a CRISPR/Cas9-based mouse model that induces MPNSTs through somatic gene editing in adult mice, allowing tumors to develop within an intact, native stromal and immune environment (18–21). These tumors recapitulate key histopathological features of patient MPNSTs. By exogenously delivering Cas9 and guide RNAs to induce tumor development, somatic CRISPR/Cas9 tumorigenesis can be combined with Cre-loxP-based genetic control of the microenvironment, enabling experimental approaches that would be challenging with traditional genetically engineered mouse models. In this study, we couple this system with genetic mast cell ablation to directly investigate the contribution of mast cells to MPNST development, proliferation, and immune regulation. We demonstrate that mast cells promote MPNST onset and growth while regulating T cell and myeloid cell populations within the tumor microenvironment. Importantly, imatinib treatment induces partially overlapping immune changes while suppressing tumor growth, demonstrating that pharmacologic intervention can also remodel the MPNST immune landscape. Together, these findings establish mast cells as important regulators of MPNST progression and immune dynamics, providing a rationale for investigating mast cell-associated activities as targets for combination therapies.

## MATERIALS AND METHODS

### Animals

Mcpt5-Cre mice were a gift from Axel Roers (22). ROSA-DTA (strain number 009669) and ROSA26 iDTR (strain number 007900) mice were obtained from Jackson Labs. Mice aged 6-14 weeks were used for Mcpt5-Cre DTA and Mcpt5-Cre iDTR studies with littermates serving as controls. Mice aged 6-11 weeks were used for iDTR studies. 129Sv/Jae mice were bred and maintained at the University of Iowa. 129/SvJae mice were used for imatinib studies. All mouse work was conducted in accordance with the University of Iowa Institutional Animal Care and Use Committee approved protocols.

### CRISPR/Cas9 tumor generation and mast cell depletion

Adenovirus expressing Cas9 and sgRNAs targeting Nf1 and Trp53 (18,20) was obtained from ViraQuest (North Liberty, Iowa). Prior to injection, the virus was mixed with DMEM and calcium phosphate and allowed to incubate for 15 minutes at room temperature. Virus was then injected into the sciatic nerve of mice to induce MPNSTs as previously described (19,21). When tumors reached a starting volume of 170-250mm^3^, they were measured by calipers 3 times each week and the tumor volume was calculated using the formula V = (π x L x W x H)/6, with *L, W,* and *H* representing the length, width, and height of the tumor in mm, respectively. Tumors were harvested at a terminal volume of 1500mm^3^ or earlier if animals showed signs of distress. For mast cell depletion studies, Mcpt5-Cre iDTR and wildtype iDTR mice with tumors 170-250mm^3^ (Day 0) were treated with 25 ng/g of diphtheria toxin (Unnicked, Calbiochem 322326) and received a second treatment one week later. Mast cell levels were determined by toluidine blue staining of slides (0.02% in 1% NaCL, pH2.2) or flow cytometry on peritoneal lavage obtained as previously described (23) at 7, 14, 21, 28, 35, and 60 days post-DTX treatment.

### Orthotopic allograft tumor generation, treatment, and growth analysis

Published murine MPNST cells with *Nf1/Cdkn2a* double knockout (21) were cultured in DMEM (Gibco, 11965092) supplemented with 10% fetal bovine serum (R&D Systems, S11150), 1% sodium pyruvate (Gibco, 11360-070), and 1% penicillin/streptomycin (Gibco, 15140-122). Cells were grown to 80-90% confluency on the day of injection. Cells were washed with 1x PBS (Gibco, 14190-144), detached from the plate with 0.25% Trypsin-EDTA (Gibco, 25200-056), and spun down at 500 x g for 5 minutes at 4°C. Cell pellets were washed in 1x PBS and 1x PBS containing calcium chloride and magnesium chloride (PBS +/+, Gibco, 14040-133), and resuspended in 1x PBS +/+. Mice were injected in the left gastrocnemius with 5 x 10^3^ cells. When the tumors reached a starting volume of 180mm^3^, mice were divided into treatment groups. Imatinib mesylate (MedChemExpress, HY-50946) was dissolved in sterile water, with mice receiving either daily IP injections of 50mg/kg imatinib or PBS. Mice were measured by calipers daily and the tumor volume was calculated using the formula V = (π x L x W x H)/6, with *L, W,* and *H* representing the length, width, and height of the tumor in mm, respectively. Tumors were harvested at 650mm^3^ for flow cytometry to capture the therapeutically responsive window.

### Preparation of tumor, tongue, and spleen tissue for flow cytometry

Tumors and tongues were washed in PBS, followed by 4.5ml of collagenase type IV (4x concentration in PBS +/+, Gibco, 17104-019) plus 0.5ml of FBS. Tissue was minced with scissors and incubated at 37°C for 1 hr on a rotary shaker at 190 rpm. After collagenase digestion, tissue was passed through a 70µm cell strainer and washed in 25ml of PBS. Spleens were minced and then pushed through a 70µm cell strainer as above. Both tumors and spleen samples were treated with ACK buffer (Gibco, A10492-01) to lyse the red blood cells. Cell suspensions from all tissues were resuspended in FACS buffer (PBS, 5% FBS, and 10mM EDTA) and kept on ice prior to staining for flow cytometry.

### Flow cytometry

Briefly, 25ul of the cell suspension was added to 96-well v-bottom plates (Costar, 07-200-108) and incubated with FC block (BioLegend, 101302) and Zombie Aqua (BioLegend 432101), Zombie NIR (BioLegend, 423105), or Live/Dead Aqua (Invitrogen, L34957) viability dye for 10 minutes on ice in the dark. Surface antibodies (Supplemental Tables 1-3) were incubated with the cells for 30 minutes on ice in the dark. Cells were then fixed (BioLegend True Nuclear Fixation Buffer, 424401) and stored at 4°C in the dark until analysis (Myeloid/Mast Cell panel) or permeabilized (Biolegend True Nuclear Permeabilization Buffer, 424401) and stained intracellularly for Tregs. Samples were run on a BD LSR II flow cytometer (Mcpt5Cre tumors) or a Cytek Aurora equipped with 5 lasers (co-cultures and imatinib tumors). Data was analyzed using FlowJo version 10 and 10.1 (Becton Dickinson). To set the gates between positive and negative populations, fluorescence minus one (FMO) controls were used.

### Differentiation of bone marrow derived mast cells (BMMCs)

Bone marrow from male C57BL/6 mice was resuspended in BMMC media (RPMI (Gibco, 11875-093), 30% Wehi-3 conditioned media (24), 10% FBS (R&D Systems, S11150), L-glutamine (Gibco, 25030-081), HEPES (Gibco, 15630-080), NaPy (Gibco, 11360-070), NEAA (Gibco, 11140-050), penicillin/streptomycin (Gibco, 15140-122), and beta mercaptoethanol (VWR, 97064-878)) plus 10ng/ml SCF and cultured in 10cm tissue culture dishes. Twice a week, the cells were centrifuged, the media exchanged, and the cells moved into a new plate. Starting at week 2, the cells were counted and adjusted to a density of 1x10^6/ml at each passage. After 5 weeks, the mast cells were fully differentiated and were used in co-culture experiments between 5- and 8-weeks post-differentiation.

### T cell isolation, activation and co-culture with BMMCs

Whole spleen cultures were obtained from male C57BL/6 mice. Spleens were minced in PBS and pushed through a 70µm cell strainer to obtain a single cell suspension. Red blood cells were lysed with ACK buffer and spleen cells were resuspended in R10 media (RPMI, 10% FBS, 1% HEPES, 1% Sodium Pyruvate, 1% GlutaMax, 50uM beta-mercaptoethanol, and penicillin/streptomycin) at a concentration of 1x10^6^ cells/ml. Naïve CD4+ T cells and CD3+ T cells were isolated from whole spleen using the MojoSort Mouse CD4 Naïve T cell Isolation Kit (Biolegend, 480039) and the MojoSort Mouse CD3 T cell Isolation Kit (Biolegend 480023) according to the manufacturer instructions. Isolated Naïve CD4+ and total CD3+ T cells were adjusted to a concentration of 1x10^6^ cells/ml in R10 media and activated with a 1:1 ratio of cells to anti-CD3/anti-CD28 Dynabeads (ThermoFisher #11456D). Whole spleen cultures were activated with a 1:2 ratio of Dynabeads to cells. All T cell co-cultures were supplemented with 100 U/ml of IL-2 (Peprotech #200-02). For the co-cultures, differentiated mast cells were resuspended in R10 media at a concentration of 1x10^6^/ml. Mast cells and T cells were combined at a 2:1 ratio along with anti-FceR1a (Biolegend, 134301, 1:250 final dilution) and 100 ng/ml SCF (recombinant Mouse SCF, Biolegend, 579702) and cultured in 96 well tissue culture plates (Day 0). Media and growth factors were exchanged daily on days 1-4 and co-cultures were transferred to 24 well plates on day 4 to accommodate the expansion of the T cells. Co-cultures were stained for flow cytometry analysis on day 6.

### Differentiation of macrophages from bone marrow and co-culture with BMMCs

Fresh or frozen bone marrow from male C57BL/6 mice was resuspended in Macrophage Differentiation Media (RPMI, 10% FBS (heat inactivated), 2mM L-glutamine, and penicillin/streptomycin) and supplemented with 10ng/ml recombinant mouse M-CSF (Biolegend, 576404) and plated onto non-tissue culture treated 10cm petri dishes (Day 0). Macrophage cultures were fed with fresh media and M-CSF on day 3. On day 5, the media was removed from the adherent macrophage cultures and exchanged with fresh media and M-CSF. Macrophages were fully differentiated by day 7. For co-cultures, macrophage cultures were washed with room temperature PBS to remove residual M-CSF. The macrophages were removed from the plates by adding 10ml of ice-cold PBS + 10mM EDTA and then scraping with a cell scraper. Macrophages were centrifuged at 300xg for 4 minutes at 4°C and resuspended in Macrophage Differentiation Media without M-CSF at a concentration of 2.5x10^5^/ml. Macrophages (1ml) were plated in 35mm non-tissue cultured treated dishes. Fully differentiated mast cells were resuspended in Macrophage Differentiation Media at a concentration of 1x10^6^ cells/ml and combined with the macrophages at a ratio of 1:2 (macrophages to mast cells) along with anti-FceR1a (Biolegend, 134301, 1:250 final dilution) and 100 ng/ml SCF (recombinant Mouse SCF, Biolegend, 579702) and cultured together for 48 hours. Co-cultures were then stained for flow cytometry analysis.

### Statistics

Statistical analysis was performed using GraphPad Prism version 10 and *P* value less than 0.05 was considered statistically significant. Data were analyzed using unpaired t-tests (two groups with equal standard deviation), Welch’s t-tests (two groups with unequal standard deviation), one-way ANOVA with Tukey’s correction for multiple comparisons (three or more groups with equal standard deviation), or Brown-Forsythe and Welch’s ANOVA with Dunnett’s correction for multiple comparisons (three or more groups with unequal standard deviation). Spider plots were analyzed by multiple unpaired t-tests with Holm’s Sidak correction for multiple comparisons.

## RESULTS

### Constitutive deletion of mast cells delays MPNST onset

Our previous findings that mast cells are enriched in rapidly-growing MPNSTs (15) led us to hypothesize that mast cell deletion could attenuate tumor initiation and progression. To test this, we combined our CRISPR/Cas9 tumorigenesis approach with Cre-loxP-based genetic ablation of mast cell populations. Mice expressing the mast cell-specific Cre driver Mcpt5-Cre (5) were crossed to mice containing a Cre-inducible diphtheria toxin (LSL-DTA) allele (25) to generate Mcpt5-Cre; LSL-DTA mice (**Figure 1A**). In contrast to littermate LSL-DTA controls, the Mcpt5-Cre; LSL-DTA mice lack mast cells throughout development and adulthood. MPNSTs were induced by sciatic nerve injection of adenovirus expressing Cas9 and guide RNAs targeting *Nf1* and *p53* (Ad-Cas9-gNF1-gp53) (18–20)(**Figure 1B**). Mast cells were undetectable in multiple tissues of Mcpt5-Cre; LSL-DTA mice, including CRISPR/Cas9-induced MPNSTs (**Figure 1C**). Notably, mast cell deletion delayed MPNST onset, with average tumor initiation occurring 122 days after injection compared to 86 days for LSL-DTA control mice (**Figure 1D**). Despite this delay, mast cell deletion did not significantly affect tumor growth rates after initiation, with tumors in both genotypes of mice requiring approximately 8 days to triple in volume (**Figure 1E**). Together, these findings demonstrate that mast cells contribute to MPNST initiation in mouse models.

**Figure 1:**
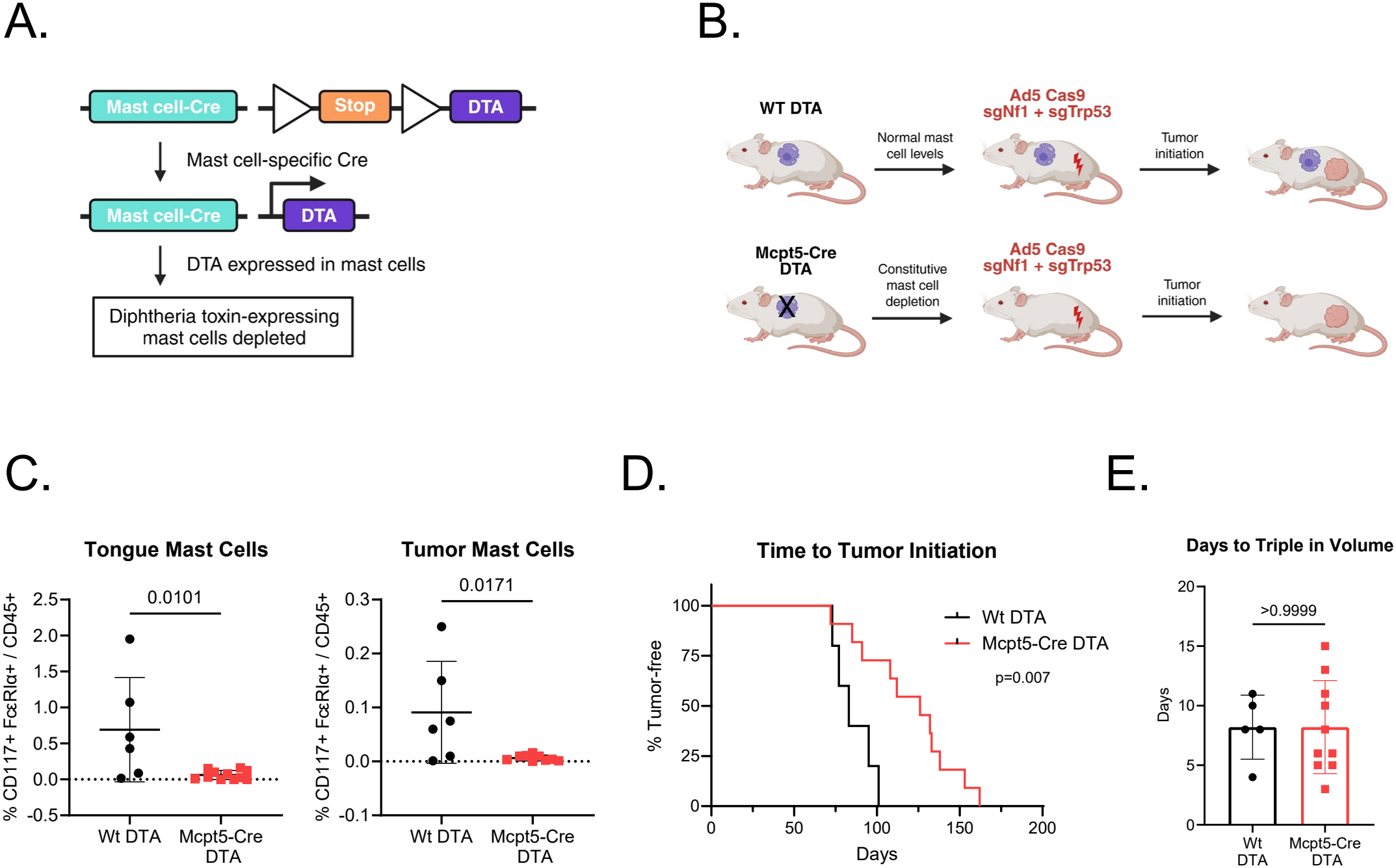
Constitutive mast cell depletion slows tumor initiation in a primary model of mouse MPNST. (**A**) Transgenic mice with a mast cell specific Cre (Mcpt5-Cre) were crossed to Rosa26 DTA mice resulting in constitutive depletion of mast cells. (**B**) MPNSTs were induced in Mcpt5-Cre DTA and Wt DTA mice by sciatic nerve injection of Adenovirus carrying Cas9 and sgRNAs targeting Nf1 and Trp53. After tumor initiation, tumor dimensions were measured three times weekly with calipers and terminal tumor tissue was collected for analysis. (**C**) Both normal (tongue) and tumor tissue from Mcpt5-Cre DTA mice showed a significant decrease in mast cells levels compared to Wt DTA littermate control. (**D**) Constitutive depletion of mast cells in Mcpt5-Cre DTA mice delayed MPNST initiation. (**E**) Once MPNSTs initiated, there were no differences detected in tumor size or growth kinetics. Size is reported as relative volume, and growth rates are reported as days required for the tumors to triple in volume. Error bars are mean + SDM. Unpaired t-test used for analysis in C, E. Log-rank test used in D.

### Depletion of mast cells in established tumors slows MPNST growth

Given the delayed MPNST onset observed following constitutive mast cell deletion, we next hypothesized that mast cell depletion could also attenuate growth of established tumors. To selectively deplete mast cells after tumor formation, we engineered a genetic model that creates a “therapeutic window” of temporary mast cell depletion by crossing Mcpt5-Cre mice with a Cre-inducible diphtheria toxin receptor (iDTR) allele (**Figure 2A**) (26). Because mice do not express an endogenous diphtheria receptor, this approach enables conditional ablation of mast cells in established MPNSTs following diphtheria toxin (DTX) injection, making this model valuable for studying therapeutic targeting of cell populations. Flow cytometry confirmed robust mast cell depletion following two weekly doses of DTX that persisted for at least three months (**Figure 2B**). Importantly, this approach was specific to mast cells, as DTX treatment did not alter the abundance of other peritoneal myeloid populations, including F4/80+ or CD11b+ cells (**Figure 2C**).

**Figure 2:**
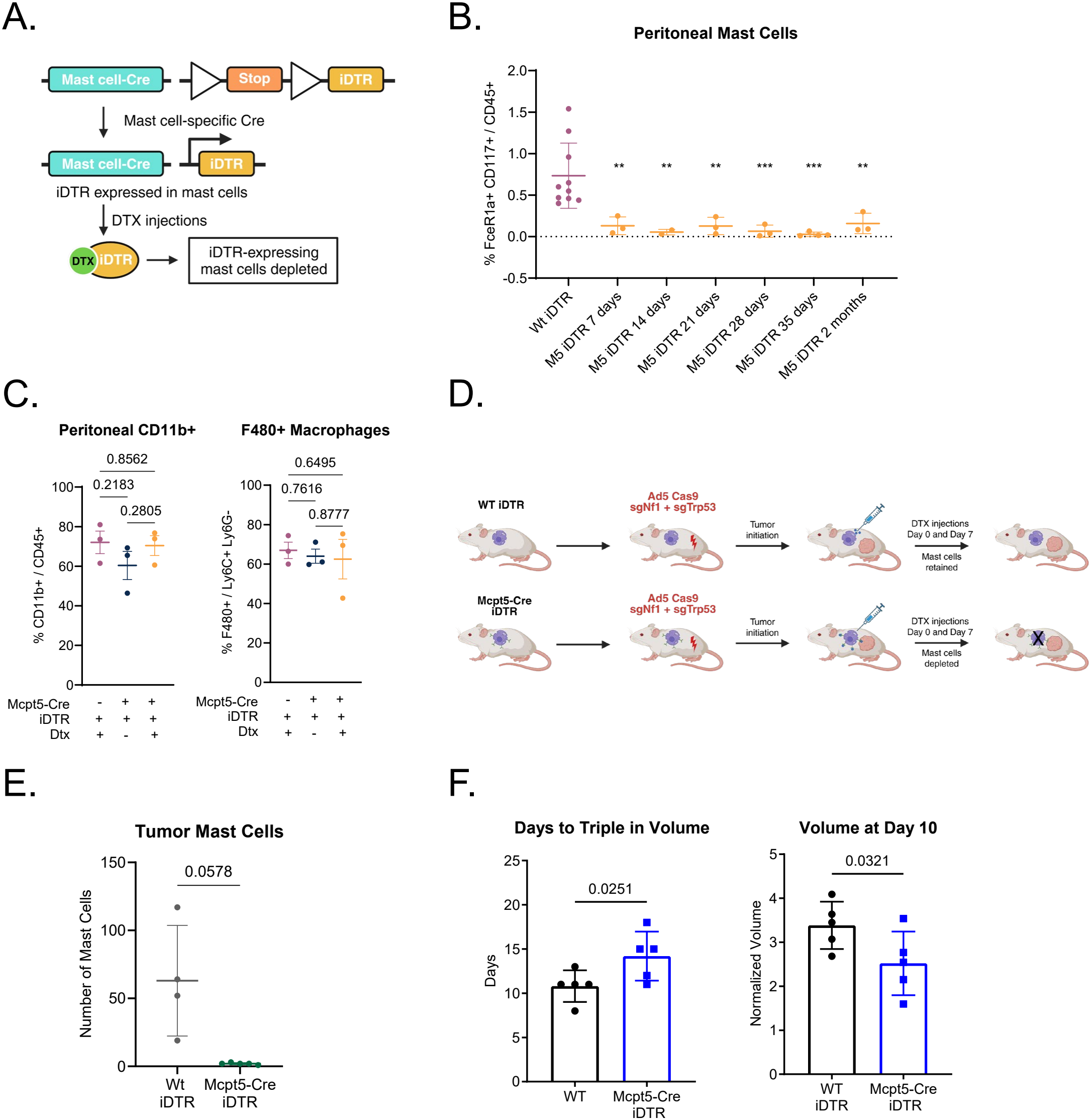
Temporal mast cell depletion slows MPNST growth. (**A**) Transgenic mice with a mast cell specific Cre (Mcpt5-Cre) were crossed to Rosa26 iDTR mice to allow for temporal control of mast cell depletion. (**B**) Flow cytometry shows sustained mast cell depletion in the peritoneum of non-tumor bearing Mcpt5-Cre (M5) iDTR mice injected with DTX. (**C**) Flow cytometry shows myeloid and macrophage levels in peritoneal lavage fluid from Mcpt5-Cre iDTR mice compared to Wt iDTR littermate controls 7 days post-DTX injection. (**D**) MPNSTs were induced in Mcpt5-Cre iDTR and Wt iDTR mice by sciatic nerve injection of Adenovirus carrying Cas9 and sgRNAs targeting Nf1 and Trp53. Upon tumor initiation, DTX was injected on days 0 and 7 to facilitate mast cell depletion in iDTR-expressing mice. Tumor dimensions were measured three times weekly with calipers, and terminal tumor tissue was collected for analysis. (**E**) Mast cell levels in terminal tumors are reduced in Mcpt5-Cre iDTR mice compared to Wt iDTR mice. (**F**) Deletion of mast cells in established MPNSTs slows tumor growth as demonstrated by relative tumor size (left) and days required for the tumors to triple in volume (right). Error bars are mean + SDM. One-way ANOVA used for analysis in B-C, Welch’s t-test used in E, unpaired t-tests used in F.

MPNSTs were generated in Mcpt5-Cre; iDTR mice and littermate iDTR control mice by sciatic nerve injection of Ad-Cas9-gNF1-gp53 (**Figure 2D**). Once tumors reached 200 mm^3^, all mice received weekly DTX injections, allowing us to evaluate the consequences of mast cell depletion in established MPNSTs. Mast cells were undetectable in tumors from DTX-treated Mcpt5-Cre; iDTR mice (**Figure 2E**). Depletion of mast cells in established MPNSTs in tumors from DTX-treated Mcpt5-Cre; iDTR mice slowed tumor growth by ∼30%, increasing the time required for tumors to triple in volume from 10.8 to 14.2 days (p=0.0251, **Figure 2F**). Mast cell-depleted tumors also exhibited reduced growth at early time points, with an average 2.5-fold increase in tumor volume at day 10 compared to 3.4-fold in control tumors. Although mast cell depletion did not completely suppress tumor growth, these findings demonstrate that mast cells contribute to the progression of established MPNSTs. Along with the constitutive deletion studies above, these findings identify a previously unrecognized role for mast cells in promoting MPNST growth.

### Mast cell deletion remodels the MPNST immune microenvironment

To determine how mast cells influence the MPNST immune microenvironment, we performed flow cytometry-based immune profiling of mast cell-deleted tumors (**Supplemental Figure 1**). Mast cell depletion resulted in substantial remodeling of both the T cell and myeloid compartments, accompanied by a modest reduction in overall immune cell infiltration (**Figure 3A**). Importantly, minimal changes were observed in the spleens of these mice, suggesting that mast cells predominantly mediate tumor-specific immune alterations rather than broad systemic changes (**Supplemental Figure 2**).

**Figure 3:**
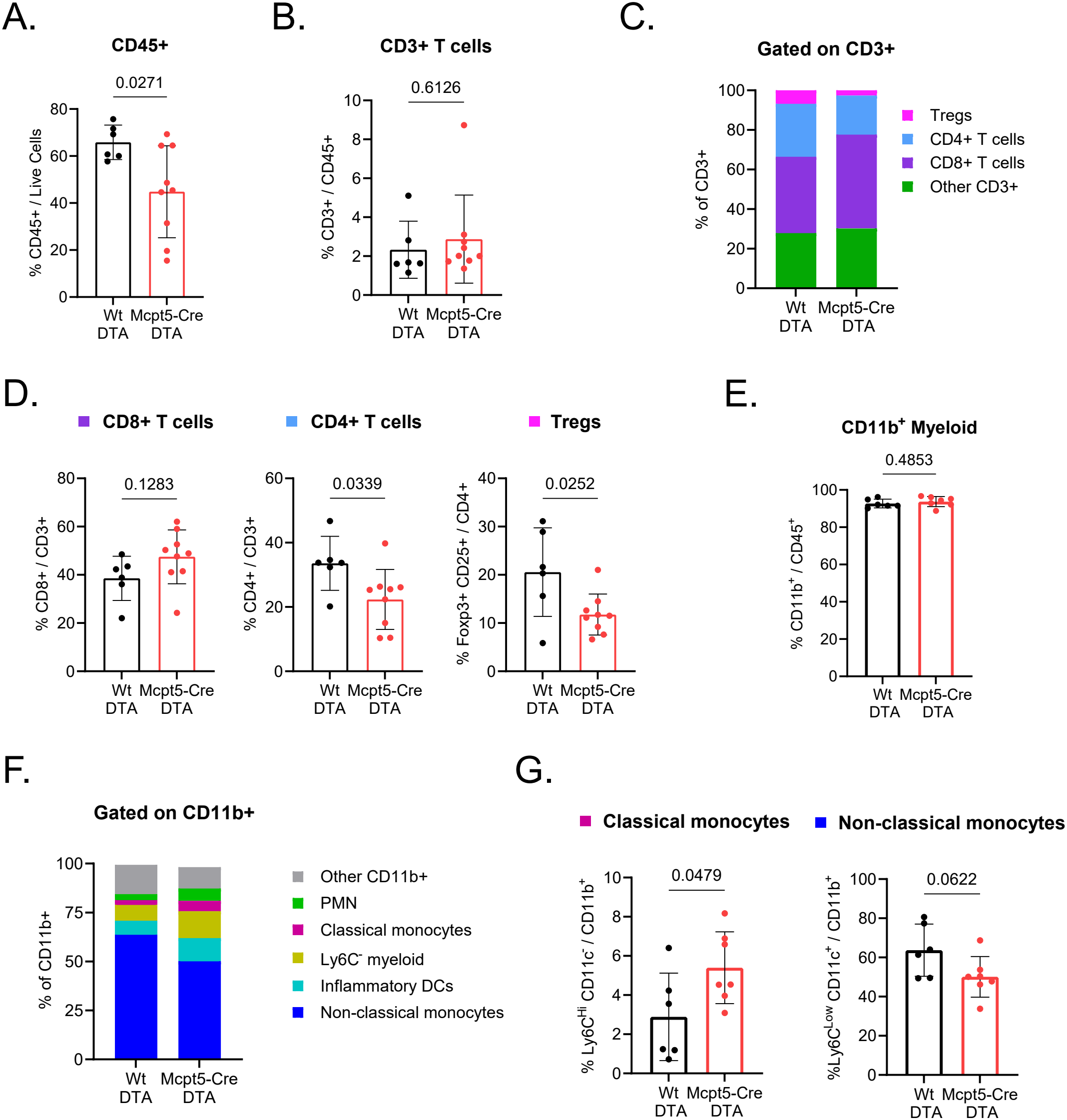
Mast cell deletion alters tumor immune populations in terminal MPNSTs. (**A**) Flow cytometry analysis shows a reduction in total tumor immune infiltrate with mast cell deletion. (**B**) Flow cytometry analysis shows no change in overall T cell levels with mast cell deletion. (**C**) Average frequencies of T cell populations as a percentage of total CD3+ cells in the tumors. Mean values were calculated from all tumors in this analysis. (**D**) Flow cytometry analysis of T cell populations show significant changes in CD4+ T cells and Tregs in mast cell-depleted MPNSTs. (**E**) Flow cytometry analysis shows no change in total CD11b+ cells in tumors with mast cell deletion. (**F**) Average frequencies of myeloid populations as a percentage of total CD11b+ cells in the tumors. Mean values were calculated from all tumors in this analysis. (**G**) Flow cytometry analysis of myeloid populations show significant changes in monocytes in mast cell-depleted MPNSTs. Tregs=regulatory T cells. Error bars are mean ± SDM. Unpaired t-test used for analysis in A-B, D-E, G.

Within the T cell compartment, overall levels of CD3+ and CD8+ T cells remained unchanged, whereas mast cell-deleted tumors contained fewer CD4+ T cells and Tregs. Notably, Treg abundance decreased by an average of 43% following mast cell depletion (**Figure 3B-D**). Although the overall abundance of CD11b+ myeloid cells was unchanged, the composition of the myeloid compartment was reorganized (**Figure 3E-F**). In particular, mast cell-deleted tumors exhibited increased levels of Ly6C^Hi^ classical monocytes (**Figure 3G**), a population implicated in chronic inflammation, immunosuppression, and tumor progression. No significant changes were observed in dendritic cells, polymorphonuclear leukocytes (PMNs), or other myeloid populations (**Supplemental Figure 3**). Collectively, these data demonstrate that mast cells regulate the *in vivo* immune composition of MPNSTs, with particularly pronounced effects on Tregs and classical monocytes.

### SCF enhances mast cell-mediated T cell and myeloid polarization

To investigate the mechanisms by which mast cells regulate immune cell dynamics, we performed co-culture experiments to determine how mast cells influence T cell and myeloid cell polarization. To mimic physiological conditions within the tumor microenvironment, we also evaluated the role of stem cell factor (SCF), an MPNST-derived ligand that binds c-KIT and enhances mast cell function (**Figure 4A-B**). T cell differentiation was assessed by culturing bone marrow-derived mast cells (BMMCs) with splenocytes in the absence or presence of SCF. Mast cells increased the abundance of CD4+ T cells and Tregs in culture, and these effects were further enhanced by SCF **(Figure 4C).** To further determine how mast cells impact Treg polarization, BMMCs were co-cultured with either total CD3+ T cells (containing both CD4+ and CD8+ populations) or isolated naïve CD4+ T cells. Mast cells significantly increased Treg abundance in total CD3+ T cell cultures, with an ∼85% increase in Tregs in the presence of SCF (**Figure 4D**). In contrast, mast cells exerted only modest, SCF-independent effects in cultures containing naïve CD4+ T cells alone, suggest that additional T cell populations contribute to SCF-enhanced mast cell-mediated Treg polarization. Notably, while previous studies have reported the effects of mast cells on Treg polarization (27,28), our findings identify SCF and CD8+ T cells as important enhancers of this process.

**Figure 4:**
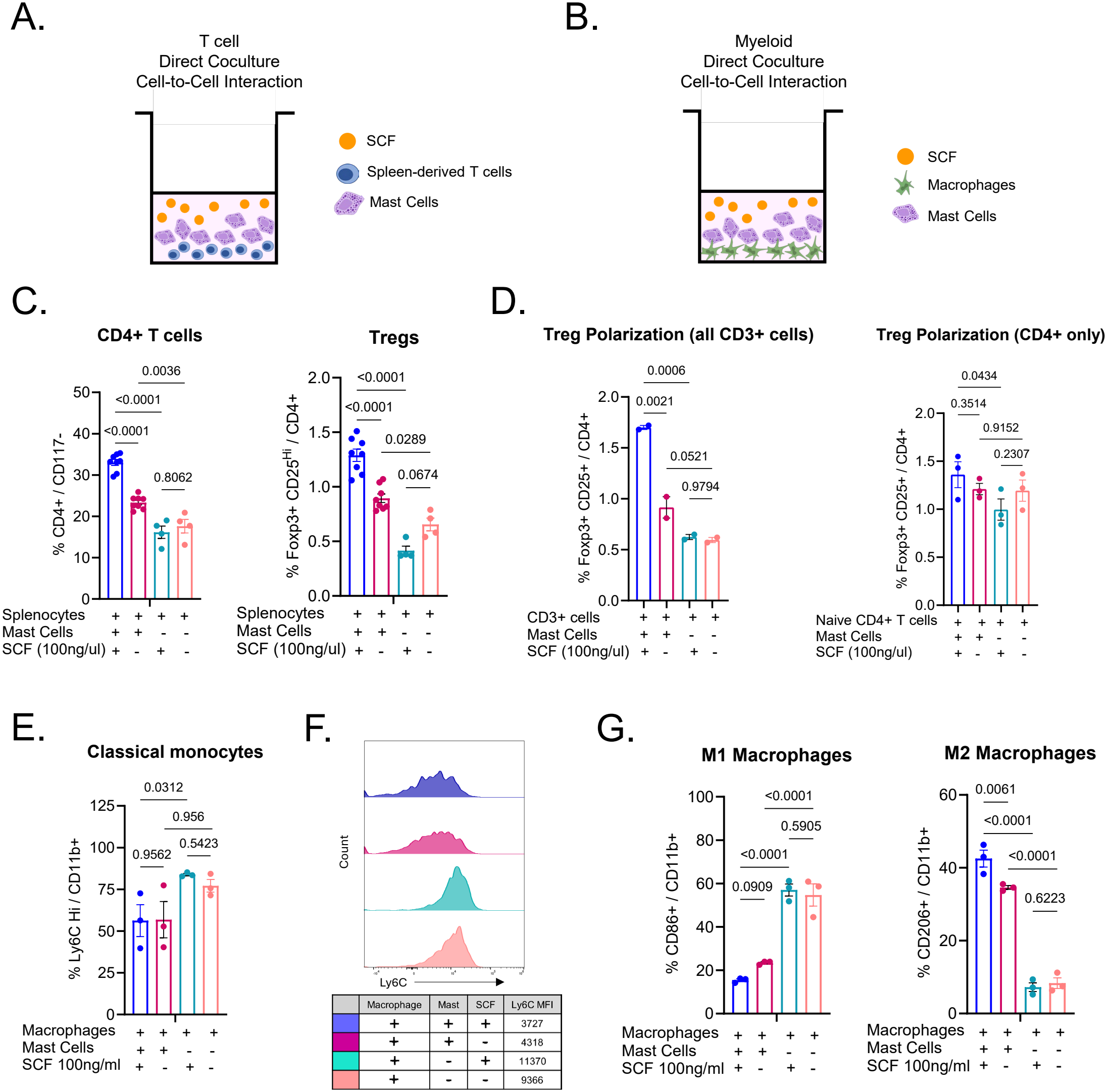
Mast cells directly influence T cell populations and macrophage polarization *in vitro*. (**A**) Co-culture of bone marrow-derived mast cells (BMMC) and spleen-derived T cells *in vitro* to assess the direct interaction of the two cell types in the presence or absence of SCF. (**B**) Co-culture of bone marrow-derived mast cells (BMMC) and bone marrow-derived macrophages *in vitro* to assess the direct interaction of the two cell types in the presence or absence of SCF. (**C**) Co-culture of T cells from activated total spleen preps with BMMC shows an SCF-dependent increase in the percentage of CD4+ T cells and Tregs in the cultures. (**D**) BMMCs combined with either activated total CD3+ cells (left) or activated naïve CD4+ T cells (right) *in vitro* indicates that mast cells can promote significant Treg polarization only when all CD3+ cells are present, not from CD4+ T cells in isolation. (**E**) Coculture of BMMC with macrophages shows an SCF-independent decrease in the percentage of classical monocytes. (**F**) Representative flow cytometry histograms of surface Ly6C expression and Ly6C MFI (geometric mean fluorescence intensity) show a decrease in Ly6C expression in the presence of mast cells. (**G**) Flow cytometry summary data show an SCF-enhanced decrease in the percentage of M1 polarized macrophages (right) and an SCF-enhanced increase in M2 polarized macrophages in the presence of BMMCs (right). Error bars are mean ± SEM in C-E, G. One-way ANOVA with Tukey’s multiple comparisons used for analysis in C-E, G. SCF=stem cell factor.

We next investigated how mast cells influence myeloid cell populations. Consistent with our *in vivo* findings, the presence of mast cells reduced levels of classical monocytes and was associated with decreased Ly6C expression. The addition of SCF had minimal additional effects on this polarization (**Figure 4E-F**). Additionally, mast cells correlated with decreased Ly6C expression on monocytes. Given the association of Ly6C^Hi^ monocytes with inflammatory and immunosuppressive pathways, these findings suggest that mast cells can influence the differentiation or activation state of tumor-associated monocytes. We next examined macrophage polarization, as alternatively activated M2-like macrophages are frequently associated with immunosuppression. Co-culture of BMMCs with unpolarized macrophages markedly increased CD206+ M2-like macrophages while simultaneously reducing CD86+ M1-like macrophages. Both phenotypes were significantly enriched in the presence of SCF (**Figure 4G**). Taken together, these results demonstrate that mast cells can directly influence T cell and myeloid cell phenotypes, promoting Treg enrichment and M2-like macrophage polarization. Importantly, SCF enhances several of these effects, suggesting that tumor-derived SCF may amplify mast cell-mediated immune regulation within the MPNST microenvironment.

### Imatinib treatment slows MPNST growth and remodels the immune landscape

Given our findings that mast cells contribute to MPNST progression and regulate immune cell populations, we next investigated whether pharmacologic targeting of mast cell-associated signaling pathways could similarly alter the MPNST immune microenvironment. Although imatinib has been evaluated in patient neurofibromas and MPNSTs, durable clinical responses have been limited (16,29), and its effects on the immune microenvironment remain poorly characterized. To investigate these effects, we used a syngeneic MPNST model that enables immune profiling of actively responding tumors. Mice were implanted orthotopically with *Nf1*/*Cdkn2*a-deleted MPNST cells (21) in the sciatic nerve and treated daily with either PBS control or imatinib (50 mg/kg) once tumors became detectable. Treatment continued until tumors reached 650 mm^3^, at which point tumors were harvested for flow cytometry immune profiling (**Figure 5A and Supplemental Figures 4-5**). By analyzing size-matched tumors rather than terminal tumors, this approach enabled assessment of treatment-associated immune changes while minimizing potential confounding effects of tumor size.

**Figure 5:**
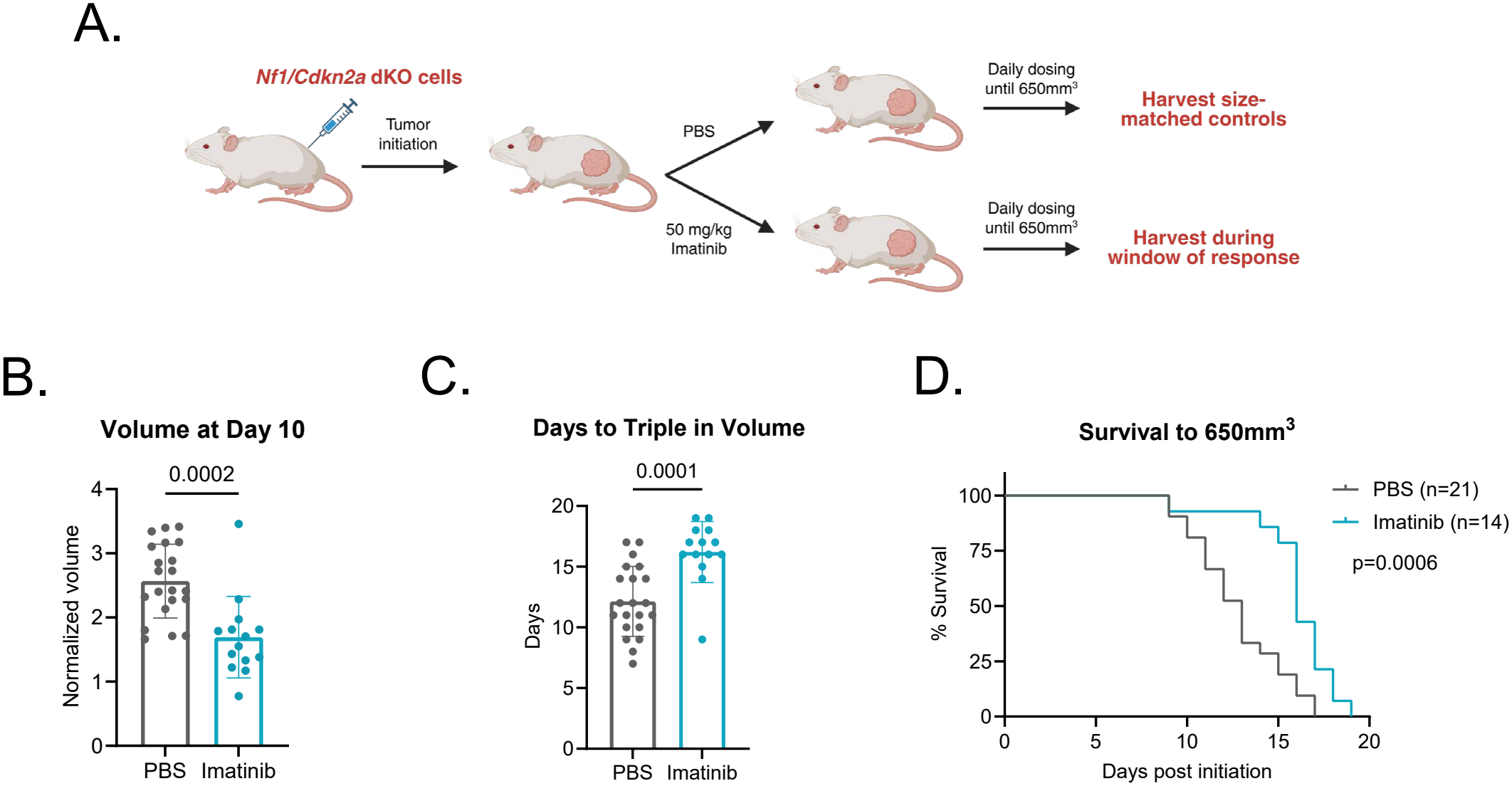
Imatinib slows growth of MPNSTs. (**A**) MPNSTs were induced in WT mice by injection of an *Nf1/Cdkn2a* dKO cell line intramuscularly. Upon tumor initiation, mice were treated with PBS or 50mg/kg/day imatinib. Tumor dimensions were measured three times weekly with calipers and tumor tissue was collected for analysis during the responsive window (∼650mm^3^). (**B**) Relative tumor size at day 10 shows a significant reduction with imatinib treatment. (**C**) Relative tumor growth rates reported as days required for the tumors to triple in volume are slower with imatinib treatment. (**D**) Kaplan-Meier curve shows that imatinib extends survival to harvest endpoint. Error bars are mean ± SDM. Unpaired t-test used for analysis in B and C. Log-rank test used in D.

Consistent with published preclinical studies, imatinib treatment significantly slowed MPNST growth and prolonged survival (**Figure 5B-E**). Immune profiling revealed significant changes in multiple immune populations, including reduced dendritic cell abundance in imatinib-treated tumors compared to size-matched controls (**Figure 6A**). Within the T cell compartment, imatinib treatment reduced CD4+ T cells but did not significantly alter overall CD8+T cells or Treg abundance (**Figure 6B-E**). To further characterize the CD8+ T cell compartment, we evaluated expression of Eomes, PD-1, and CD103 (**Figure 6F**). While markers of T cell exhaustion were not significantly altered, imatinib treatment significantly reduced the abundance of Eomes+CD8+ and CD103+CD8+ T cells, suggesting changes in CD8+ T cell differentiation and memory-associated populations.

**Figure 6:**
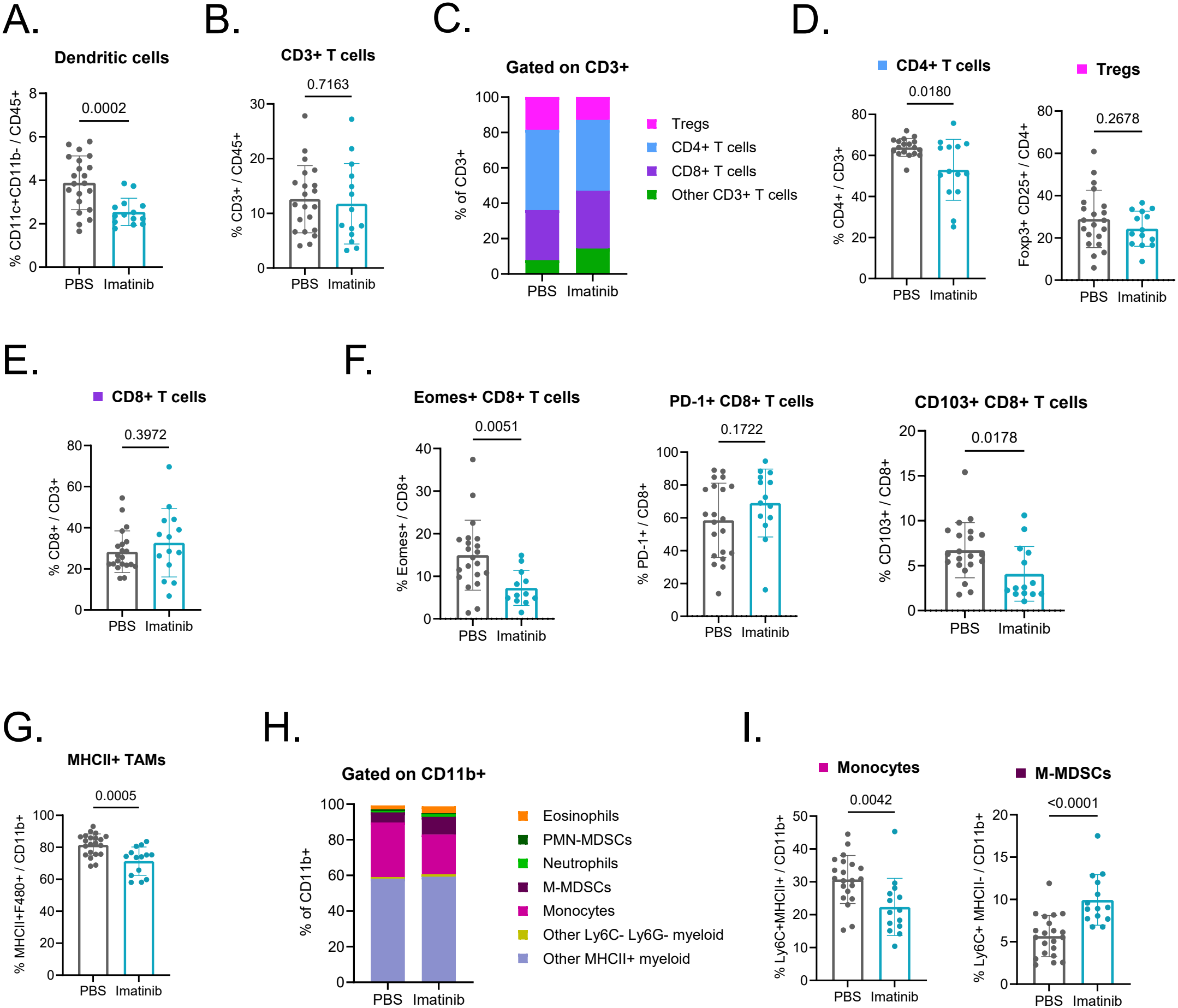
Imatinib alters tumor immune populations in responding MPNSTs. (**A**) Flow cytometry analysis shows a reduction in total dendritic cells with imatinib treatment. (**B**) Flow cytometry analysis shows no change in overall T cell levels with imatinib treatment. (**C**) Average frequencies of T cell populations as a percentage of total CD3+ cells in the tumors. Mean values were calculated from all tumors in this analysis. (**D**) Flow cytometry analysis of T cell populations shows significant changes in CD4+ T cells in imatinib-treated MPNSTs. Tregs=regulatory T cells. (**E**) Flow cytometry analysis shows no change in overall CD8+ T cell levels with imatinib treatment. (**F**) Flow cytometry analysis of CD8+ T cells show significant changes in exhausted and tissue-resident memory populations with imatinib treatment. (**G**) Flow cytometry analysis of F480+ populations shows significant changes in MHCII+ tumor-associated macrophages (TAMs) with imatinib treatment. (**H**) Average frequencies of myeloid cell populations as a percentage of total CD11b+ cells in the tumors. Mean values were calculated from all tumors in this analysis. (**I**) Flow cytometry analysis of Ly6C+ myeloid populations shows significant changes in monocytes and monocytic myeloid-derived suppressor cells (M-MDSCs) with imatinib treatment. Error bars are mean ± SDM. Unpaired t-tests used for analysis in A-B, D-G, I.

Imatinib treatment also substantially remodeled the myeloid compartment (**Figure 6G-J**). Notably, imatinib decreased MHCII+ tumor-associated macrophages (TAMs) and overall monocyte abundance, accompanied by a reciprocal increase in monocytic myeloid-derived suppressor cells (M-MDSCs). Minimal changes were observed in other myeloid populations, including M2-like macrophages (**Supplemental Figure 6**). These findings reveal that imatinib alters multiple immune populations within MPNSTs, with several changes paralleling those observed following genetic mast cell depletion, including reduced CD4+ T cell abundance and altered myeloid composition. Although the effects of imatinib were not identical to those of genetic mast cell ablation, both approaches induced substantial immune remodeling, supporting the therapeutic potential of targeting mast cell-associated signaling pathways. Together, these findings demonstrate that pharmacologic modulation of the MPNST immune microenvironment may provide opportunities for combination therapies designed to enhance anti-tumor immunity.

## DISCUSSION

This study identifies mast cells as important regulators of MPNST development, progression, and immune polarization. Using complementary genetic models of constitutive and inducible mast cell ablation, we demonstrate that mast cells promote both MPNST onset and growth of established tumors. Mast cell depletion also significantly remodeled the MPNST immune microenvironment, reducing regulatory T cells and altering myeloid cell populations. Complementary co-culture studies demonstrated that mast cells promote Treg enrichment and M2-like macrophage polarization, effects that were enhanced by stem cell factor (SCF), a tumor-derived ligand of c-KIT. Finally, imatinib treatment suppressed MPNST growth and induced immune alterations that partially overlapped with genetic mast cell depletion. Together, these findings establish mast cells as active drivers of MPNST progression and immune dynamics, providing rationale for investigating mast cell-associated signaling pathways as targets for combination therapies.

Previous studies have established an essential role for mast cells in neurofibroma formation, and our findings extend their tumor-promoting functions to malignant MPNSTs. A major strength of this study is the ability to investigate mast cell function at distinct stages of tumor development using complementary genetic approaches in immune-competent MPNST models. Combining CRISPR/Cas9-mediated somatic tumorigenesis with Cre-loxP-controlled mast cell ablation enabled us to independently manipulate the immune microenvironment without altering tumor-initiating genetic events. Constitutive mast cell deletion delayed MPNST onset without impacting tumor growth rates, while depletion of mast cells in established tumors significantly slowed tumor growth. These differences may reflect distinct immune landscapes between the two models, acute consequences of mast cell depletion in established tumors, or compensatory adaptations in constitutively mast cell-deficient mice. Thus, the consequences of mast cell targeting may depend on the stage of tumor development. Differences were also observed between genetic mast cell depletion and pharmacologic treatment with imatinib. Although both approaches altered immune cell populations, genetic ablation reduced Tregs, whereas imatinib treatment did not affect Treg abundance. These differences may reflect the broader kinase targets of imatinib, differences between autochthonous and transplantation models, or the timing of immune profiling. Notably, although imatinib reproduces certain immune changes observed after mast cell depletion, its effects should not be interpreted as exclusively mast cell-dependent.

Our findings reveal a complex role for mast cells in shaping the MPNST immune microenvironment. Several observations support a role for mast cells in establishing and maintaining immunosuppressive cell populations. For example, both *in vivo* genetic depletion and co-culture experiments demonstrated that mast cells promote Treg enrichment, while co-culture with mast cells increased M2-like macrophage polarization. These effects were enhanced by SCF, suggesting that tumor-derived SCF may amplify mast cell-mediated immune polarization. Similar tumor-promoting functions of mast cells have been reported in other preclinical solid tumor models, including pancreatic cancer (30) and osteosarcoma (31), highlighting the broad contribution of mast cells to tumor progression and immune regulation across different cancer types.

However, our findings also suggest that mast cell targeting does not uniformly reverse immunosuppression. Genetic mast cell depletion increased Ly6C^Hi^ classical monocytes, a population that can contribute to inflammatory and immunosuppressive processes. Similarly, imatinib treatment increased monocytic myeloid-derived suppressor cells (M-MDSCs), which are commonly associated with suppression of anti-tumor T cell activity. These observations suggest that while mast cell targeting reduces certain immunosuppressive populations, it can also alter myeloid populations in ways that may sustain immunosuppression. Such complexity may limit the effectiveness of single-agent approaches and suggest that targeting additional immunosuppressive pathways may be necessary to maximize therapeutic benefit.

The ability to remodel the immune microenvironment has important therapeutic implications for MPNSTs, which have poor responses to single-agent immune checkpoint blockade. Although imatinib monotherapy has shown limited clinical efficacy in MPNSTs, our findings suggest that its immunomodulatory effects may provide opportunities beyond direct tumor growth inhibition. In particular, mast cell-directed strategies could potentially be combined with checkpoint blockade, inhibitors of immunosuppressive myeloid populations, or other immune-modulating approaches to enhance anti-tumor responses. Targeting the SCF/c-KIT axis may also provide a strategy to interfere with mast cell-associated immune polarization, although broader effects on other c-KIT-expressing populations will require consideration. Given the increase in Ly6C^Hi^ monocytes following mast cell depletion and M-MDSCs following imatinib treatment, combinations that address potentially counteracting myeloid responses may be particularly valuable. Future studies will be needed to determine if these immune changes translate into improved therapeutic efficacy and to identify effective combination strategies. Together, these findings establish mast cells as important regulators of MPNST progression and immune remodeling, providing a foundation for therapeutic approaches targeting mast cell-associated signaling pathways in these aggressive sarcomas.

## Acknowledgments

We are grateful for the assistance provided by the Flow Cytometry Core Facility and Viral Vector Core at the Holden Comprehensive Cancer Center and University of Iowa College of Medicine.

