## Supplemental Data for "Mast cells promote Malignant Peripheral Nerve Sheath Tumor progression and regulate dynamics of the immune microenvironment"

### SUPPLEMENTAL FIGURE LEGENDS

**Supplemental Figure 1: Gating scheme for DTA flow.** (A) Representative flow cytometry gating strategy for intratumoral T cell and myeloid populations from Mcpt5-Cre DTA and wildtype DTA mice.

**Supplemental Figure 2: Mast cell depletion does not dramatically alter immune populations in the spleens of tumor-bearing mice.** (**A**) Flow cytometry analysis of total CD45+ cells in the spleens of tumor-bearing mice. (**B**) Flow cytometry of T cell populations in the spleens of tumor-bearing mice. (**C**) Flow cytometry analysis of myeloid populations in the spleens of tumor-bearing mice. Error bars are mean $\pm$ SDM. Unpaired t-tests used for analysis in A-C. Tregs=regulatory T cells, DCs=dendritic cells, PMN=polymorphonuclear cells.

**Supplemental Figure 3: Additional immune populations from DTA flow.** (**A**) DCs in Mcpt5-Cre DTA and Wt DTA tumors. (**B**) Additional myeloid populations from immunophenotyping of Mcpt5-Cre DTA and Wt DTA tumors. Error bars are mean $\pm$ SDM. Unpaired t-tests used for analysis in A-C. DCs=dendritic cells, PMN=polymorphonuclear cells.

**Supplemental Figure 4: Gating scheme for imatinib T cell flow.** (**A**) Representative flow cytometry gating strategy for intratumoral T cell populations from PBS and imatinib-treated tumors.

**Supplemental Figure 5: Gating scheme for imatinib myeloid flow.** (**A**) Representative flow cytometry gating strategy for intratumoral myeloid populations from PBS and imatinib-treated tumors.

**Supplemental Figure 6: Additional immune cell populations from imatinib flow.** (**A**) Dendritic cell populations from tumor immunophenotyping show a reduction in CD103+ DCs with imatinib treatment. (**B**) Flow cytometry analysis shows no change in total CD11b+ cells with imatinib treatment. (**C**) Flow cytometry analysis of M1 and M2 macrophage subsets shows no change with imatinib treatment. (**D**) Flow cytometry analysis of additional CD11b+ populations from ladder plot show no change with imatinib treatment. Error bars are mean $\pm$ SDM. Unpaired t-tests used for analysis in A-D. DCs=dendritic cells, PMN-MDSCs=polymorphonuclear myeloid-derived suppressor cells.

### Supp. Figure 1

A.

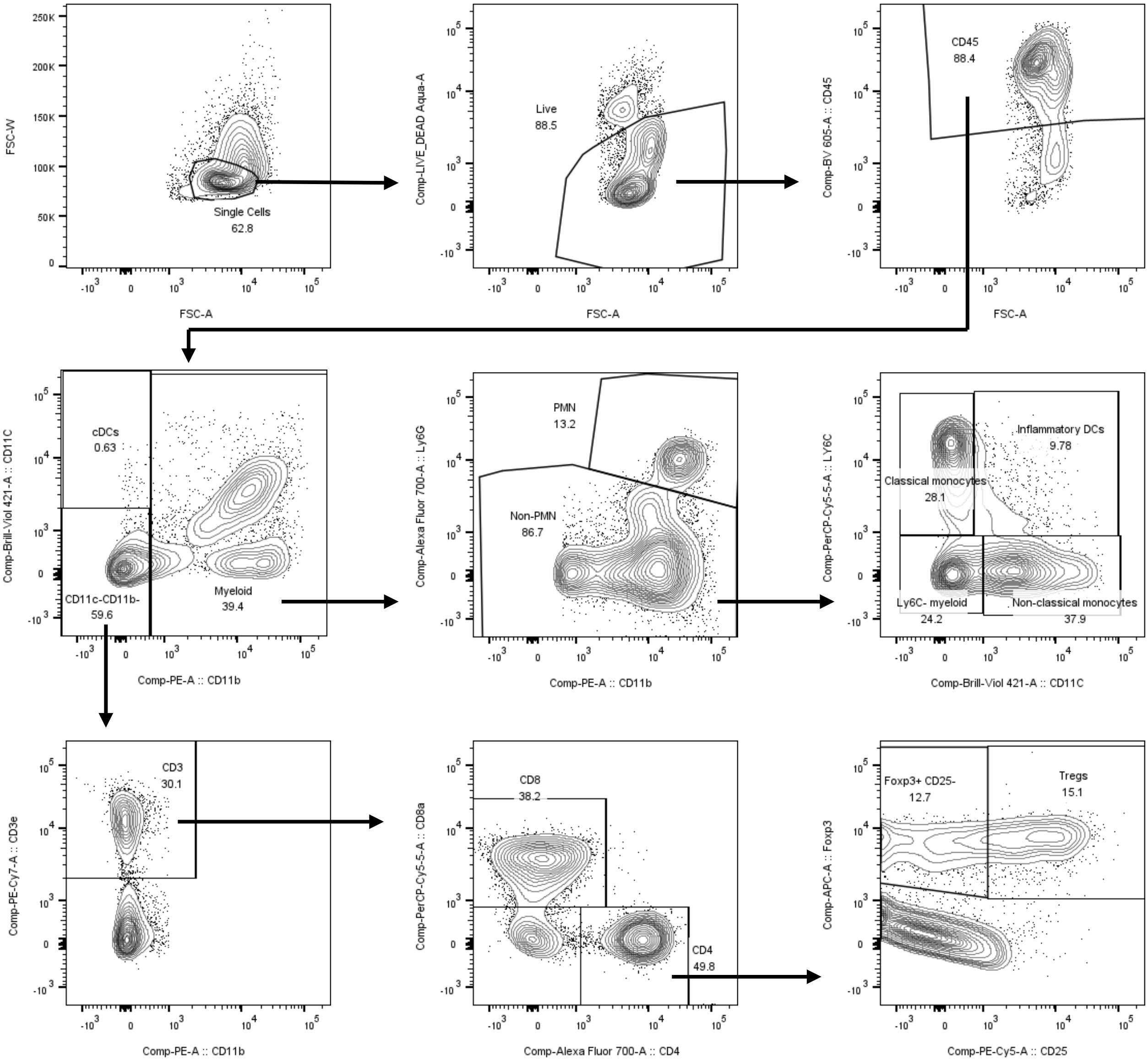

### Supp. Figure 2

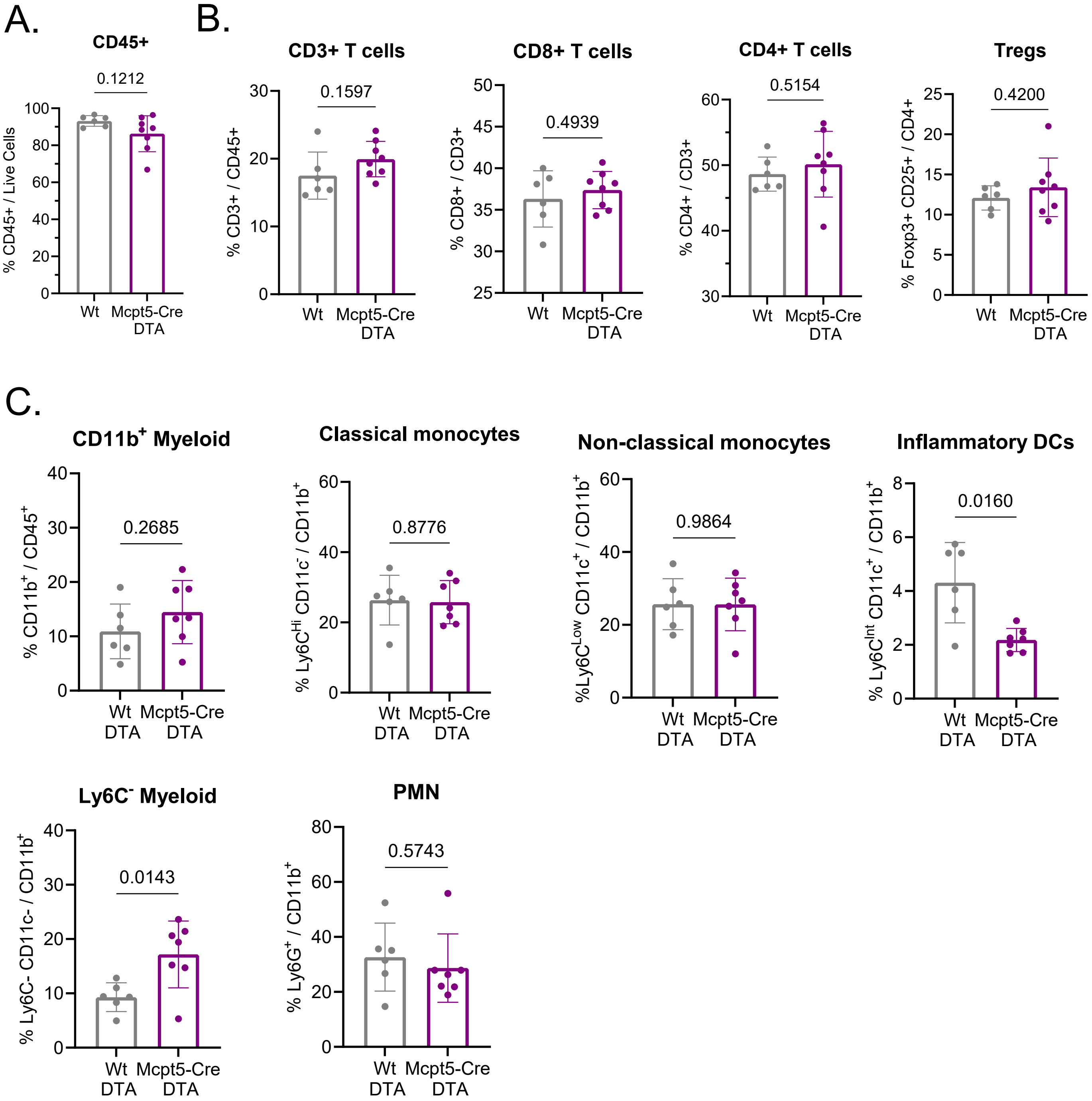

### Supp. Figure 3

A.

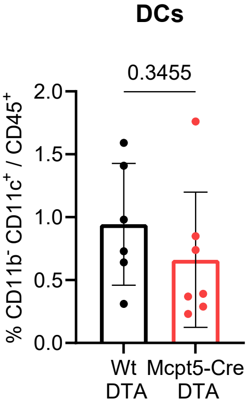



B.

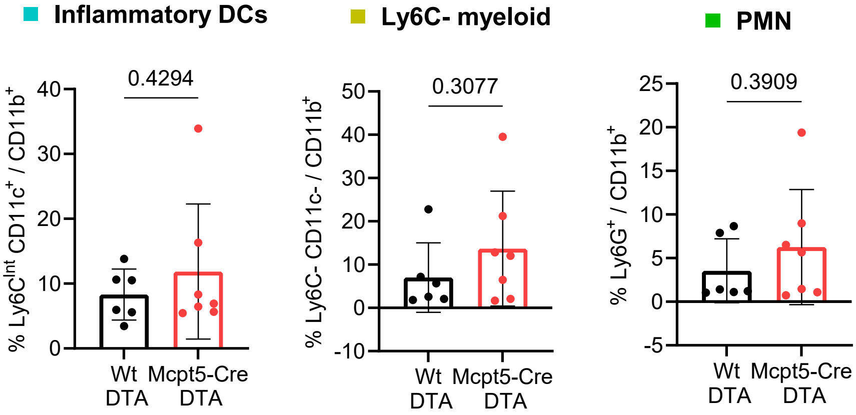

### Supp. Figure 4

A.

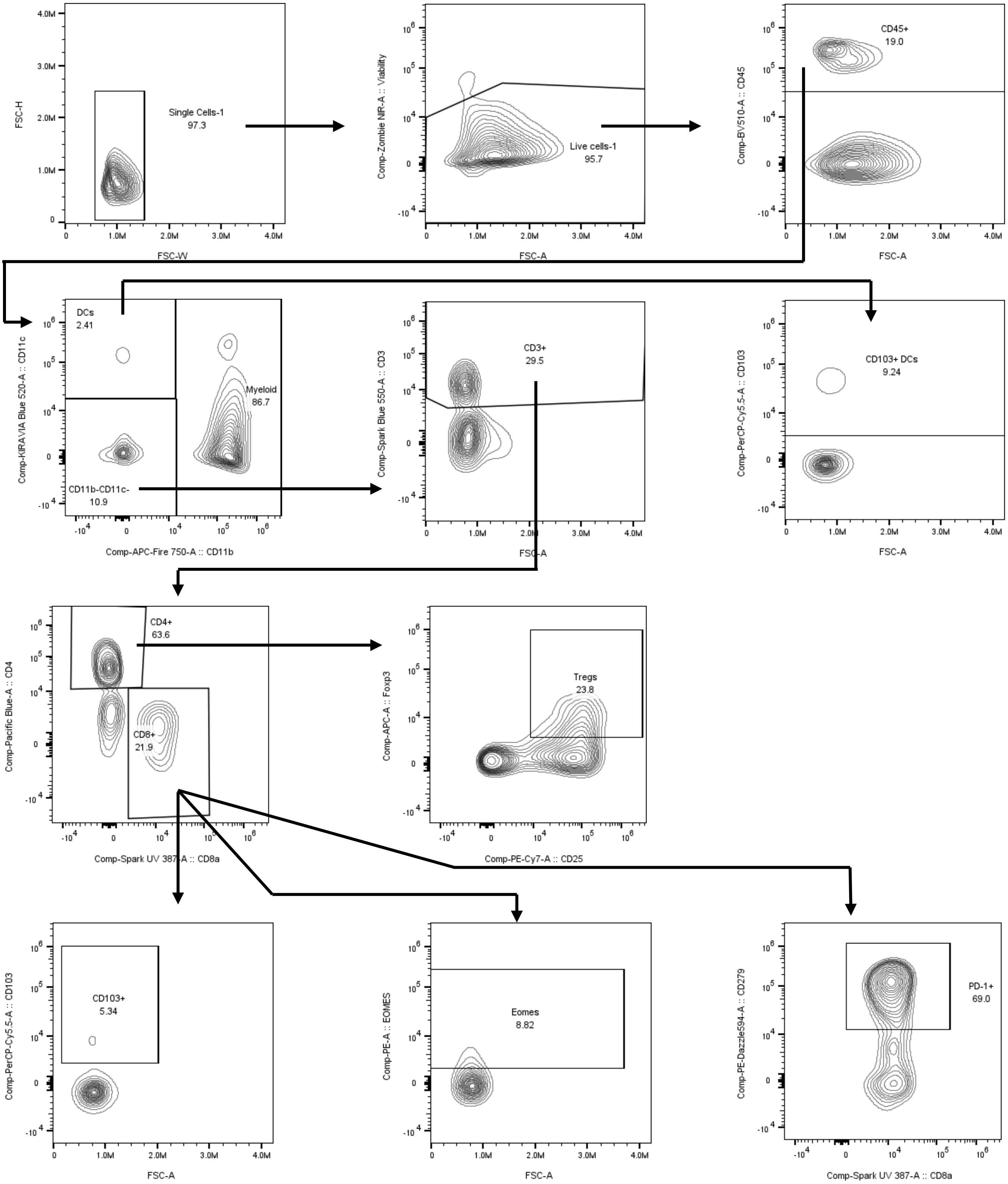

### Supp. Figure 5

A.

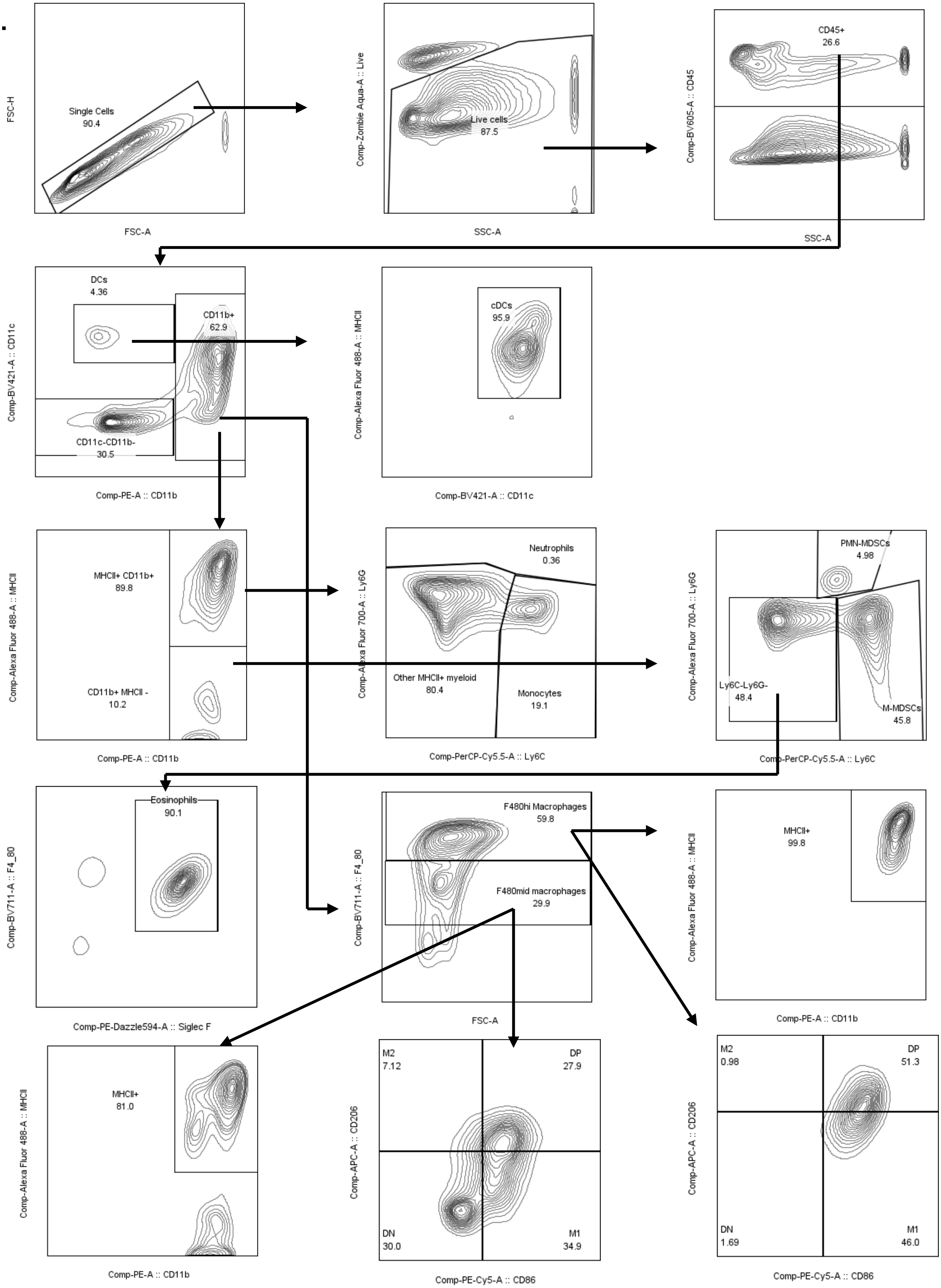

### Supp. Figure 6

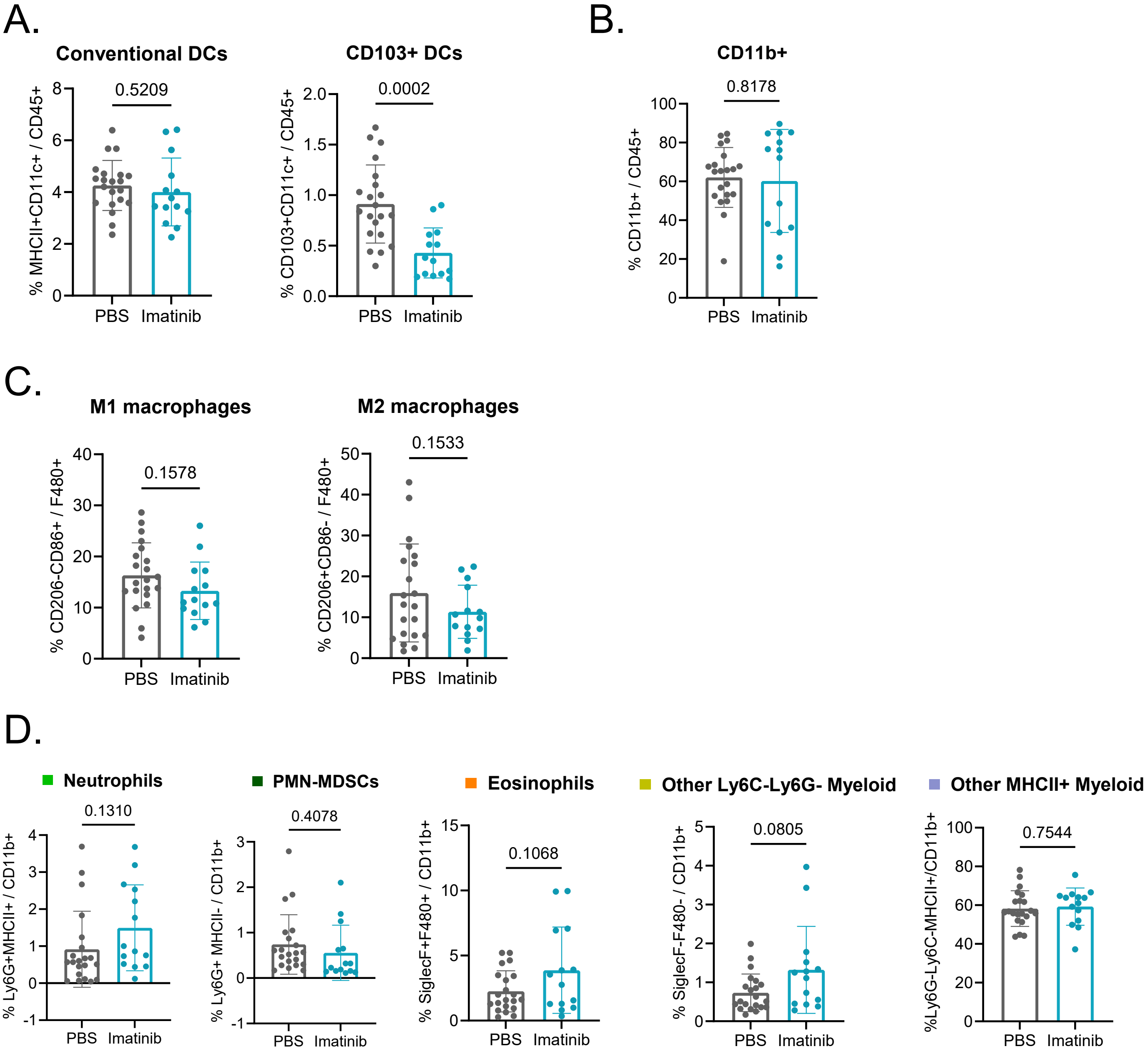

Table S1: Flow Cytometry Antibodies for Mcpt5Cre-DTA studies

| Antibody (Clone) | Fluorophore | Source |
| --- | --- | --- |
| CD45 (30-F11) | BV605 | Biolegend (103140) |
| CD11b (M1/70) | PE | Biolegend (101208) |
| CD11c (N418) | BV421 | Biolegend (117330) |
| CD3e (145-2C11) | PE-Cyanine 7 | eBioscience (25-0031-82) |
| CD4 (GK1.5) | Alexa Fluor 700 | eBioscience (56-0041-82), Biolegend (100430) |
| CD8a (53-6.7) | PerCP-Cyanine 5.5 | eBioscience (45-0081-82), Biolegend (100734) |
| CD25 (PC61.5) | PE-Cy5 | eBioscience (15-0251-82) |
| Foxp3 (FJK-16s) | APC | eBioscience (17-5773-82) |
| FceR1a (MAR-1) | APC | eBioscience (17-5898-82), Biolegend (134316) |
| CD117 (2B8) | PE-Cyanine 7 | eBioscience (25-1171-82), Biolegend (105814) |
| Ly6G (1A8) | Alexa Fluor 700 | Biolegend (127622), Biolegend (127622) |
| Ly6C (HK1.4) | PerCP-Cyanine 5.5 | eBioscience (45-5932-82), Biolegend (128012) |
| CD206 | APC | Biolegend (141708) |
| CD86 | PE-Cy5 | Biolegend (105016) |
| CD117 (2B8) | BV605 | Biolegend (105847) |
| FC block: CD16/32 (93) | N/A | Biolegend (101302) |

Table S2: Flow Cytometry Antibodies for imatinib T cell panel

| Antibody (Clone) | Fluorophore | Source |
| --- | --- | --- |
| CD45 (30-F11) | BV510 | Biolegend (103137) |
| CD11b (M1/70) | APC/Fire 750 | Biolegend (101261) |
| CD11c (N418) | KIRAVIA Blue 520 | Biolegend (117363) |
| CD3e (17A2) | Spark Blue 550 | Biolegend (100259) |
| CD4 (RM4-5) | Pac Blue | Biolegend (100531) |
| CD8a (53-6.7) | Spark UV 387 | Biolegend (100798) |
| CD25 (PC61) | PE-Cy7 | Biolegend (102016) |
| CD279 (29F.1A12) | PE/Dazzle 594 | Biolegend (135228) |
| CD103 (2E7) | PerCP/Cy5.5 | Biolegend (121416) |
| Foxp3 (FJK-16s) | APC | eBioscience (17-5773-82) |
| Eomes (W17001A) | PE | Biolegend (157705) |
| FC block: CD16/32 (93) | N/A | Biolegend (101302) |

Table S3: Flow Cytometry Antibodies for imatinib myeloid panel

| Antibody (Clone) | Fluorophore | Source |
| --- | --- | --- |
| CD45 (30-F11) | BV605 | Biolegend (103140) |
| CD11b (M1/70) | PE | Biolegend (101208) |
| CD11c (N418) | BV421 | Biolegend (117330) |
| CD117 (2B8) | PE/Cy7 | Biolegend (105814) |
| IA/IE (M5/114.15.2) | AF488 | Biolegend (107616) |
| Ly6C (HK1.4) | PerCP/Cy5.5 | Biolegend (128012) |
| Ly6G (1A8) | AF700 | Biolegend (127622) |
| F4/80 (BM8) | BV711 | Biolegend (123147) |
| CD86 (GL-1) | PE/Cy5 | Biolegend (105016) |
| CD206 (C068C2) | APC | Biolegend (141708) |
| Siglec-F (S17007L) | PE/Dazzle 594 | Biolegend (155530) |
| FceR1a (MAR-1) | APC/Fire 750 | Biolegend (134340) |
| FC block: CD16/32 (93) | N/A | Biolegend (101302) |
